# Regenerable scientific software: an AI agent builds and validates a macromolecular crystallography suite

**DOI:** 10.64898/2026.11.24.768798

**Authors:** Andre Schutzer Godoy

## Abstract

Crystallographic software is powerful but largely fixed: adapting it to a new experimental question requires specialist programming and long development cycles. Here we present Sextant, an open-source macromolecular crystallography suite written and iteratively extended by a large-language-model agent, in which each instrument is validated against experimental data rather than by code inspection. Sextant runs in a web browser on a single GPU. Its core instruments for data processing, molecular replacement, model building and refinement share one engine and were validated on independent sets of PDB entries. We focus on what this regenerable core made possible. When local refinement could not correct misplaced main chain, the agent added a GPU grid-box backbone search to Sextant Refine, optimized it against a benchmark that it generated itself, and used it to rebuild a 25-residue loop mispredicted by AlphaFold to within 1 Å of the deposited structure without manual intervention. From natural-language requests, the agent generated fragment-screening instruments: Sextant Events recovered 110 of 117 ligand events in a SARS-CoV-2 Mac1 screen, and a site-specific variant detected NSP15 fragment hits through the displacement of a buffer citrate, ranking all 10 published active-site hits among the 15 most depleted data sets. Sextant Survey reassessed 88,101 ligands in 44,752 PDB entries against their own omit maps, and the resulting benchmark raised Sextant’s top-ranked ligand-placement accuracy on held-out structures from 87.4% to 92.9%. Released with its source code, specifications and validation records, Sextant treats scientific software as an open, regenerable instrument that can be inspected, tested and specialized by others.

## Introduction

Macromolecular crystallography relies on a mature ecosystem of programs that turn diffraction images into atomic models. XDS, DIALS, Aimless, CCP4, Phaser, REFMAC, Phenix and Coot embody decades of algorithmic development^1–9^ and underpin the hundreds of thousands of structures in the Protein Data Bank (PDB)^10^. Yet adapting these programs to a new experimental condition, an unusual structural feature or a specialized question requires programming expertise, familiarity with complex codebases and changes that are hard to distribute and maintain. When data do not fit conventional workflows, as with large comparative analyses, unusual detectors, low-occupancy binding events or partially occupied conformations, researchers must approximate the problem with available tools, write custom scripts or wait for the functionality to appear. The gap between a scientific question and the computational instrument needed to answer it can be substantial.

Large language models offer a way to close this gap. AI agents can now interpret specifications, write software modules, run programs, inspect failures and revise their own code^11,12^. Scientific software could therefore be treated as a regenerable instrument, generated and adapted for the problem at hand rather than distributed as a fixed product. Such software cannot be judged by whether its code looks plausible or runs without errors, however: its output must agree with experimental observations.

Macromolecular crystallography is an unusually favourable field for this approach. Every stage of structure determination produces measurable quantities (merging statistics, molecular-replacement scores, crystallographic residuals, electron-density maps and stereochemical restraints) that can be compared with experimental data and with independent reference programs. These quantities provide an external validation framework in which AI-generated software is tested by its scientific outcomes rather than by code inspection.

Here we introduce Sextant, an open-source crystallography suite generated, validated and customized by an AI agent. Its instruments run in a web browser, compute on the GPU through WebGPU and exchange standard files with established programs. We first describe the core instruments for data processing, molecular replacement (MR), model building and refinement, and the validation that makes them a reliable base. We then focus on the applications that this base made possible: a global backbone search that the agent added to refinement and optimized against a benchmark it generated itself; fragment-screening instruments generated from natural-language requests, including one that detects binding through the displacement of a buffer molecule; and a reassessment of 88,101 PDB ligands whose verdicts became a benchmark that improved Sextant’s own ligand placement. Because the source code, specifications and validation records are open, each of these instruments can be inspected, benchmarked independently and regenerated by others.

## Results

### An agentic framework for developing crystallographic instruments

Sextant was generated by an AI agent (Claude Opus 5.5 and Claude Fable 5.2, Anthropic) from interactive natural-language specifications. Rather than asking for isolated functions, we described the intended scientific operations, inputs and outputs, mathematical requirements and validation criteria; the agent wrote the code, ran the programs and revised the implementation whenever its results disagreed with experimental data or reference software.

Each instrument consists of a scientific specification, an executable codebase and a validation record that links every software version to the data sets, reference comparisons and performance criteria used to assess it. Every modification produces a new version, so the evidence behind each release can be traced. Development thus becomes an iterative cycle of specification, code generation, external validation, practical use and customization, and a customized instrument does not inherit the validation status of its parent until it has been tested against the relevant benchmark.

All instruments, from data processing to visualization and analysis, share one architecture. Each is a browser application that holds reflection and density arrays in GPU memory; image processing, rotation and translation searches, structure factors and refinement gradients run as WebGPU compute kernels. Shared modules for symmetry, Fourier transforms, structure factors, maps and restraints are reused across instruments (Build and Refine share one refinement engine; Events and Batch share one data-set manager), and standard formats (MTZ, PDB and mmCIF) allow any step to be replaced by, or compared with, a conventional program. Sextant is open source: the code of every instrument is released together with its software core (shared modules, specifications, benchmark data sets and validation records), which can be given to an AI agent to regenerate or specialize the software (Code availability).

### A validated core for structure determination

The Sextant Core comprises four interoperable instruments covering data processing (Process), molecular replacement (MR), model building (Build) and refinement (Refine) (Fig. 1). They can be run separately or chained in Sextant Pipeline from raw images to a refined model.

**Figure 1.**
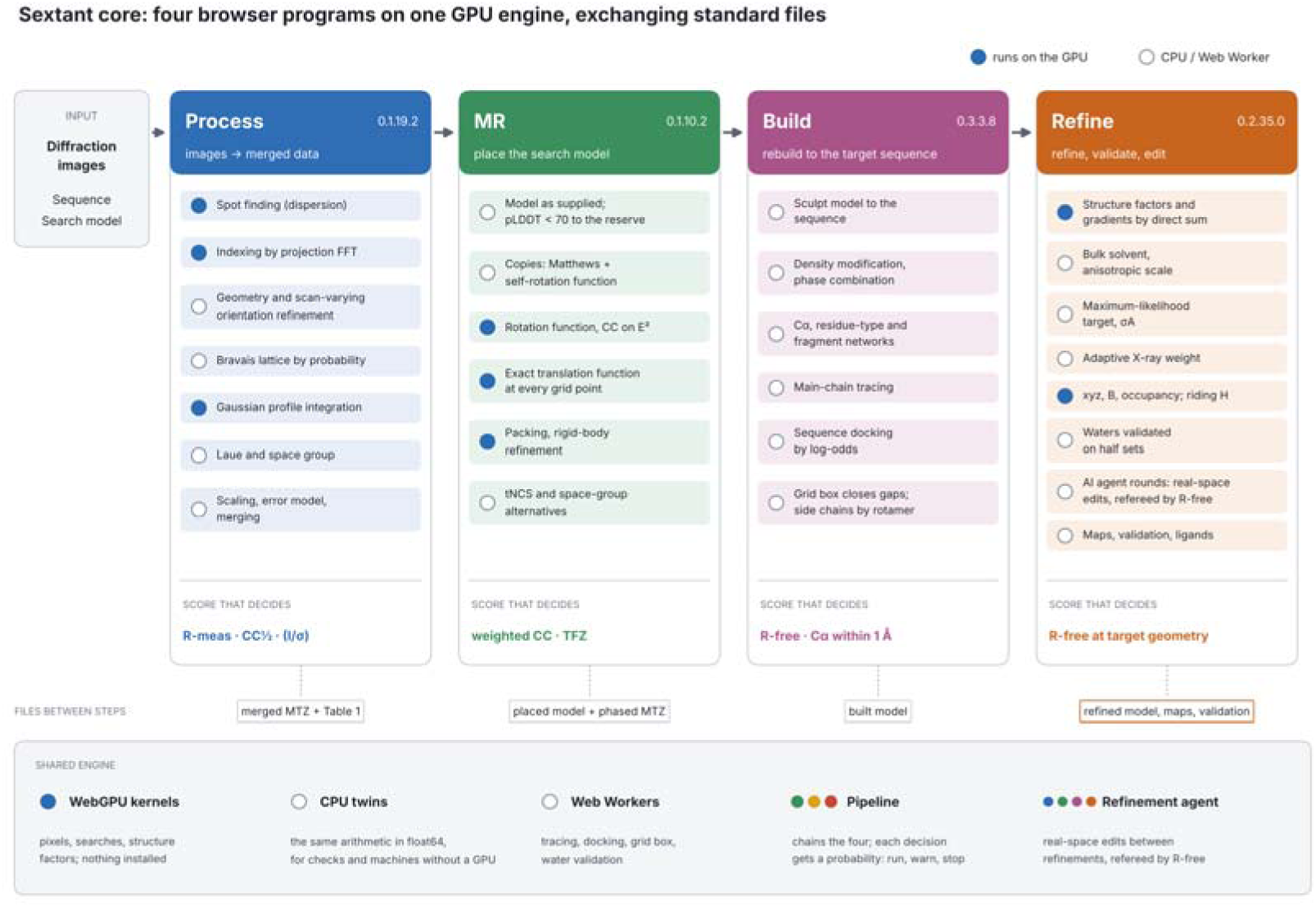
Sextant Core: four browser programs on one GPU engine, exchanging standard files. Diffraction images, the target sequence and a search model go in. Four programs run in order: Sextant Process (0.1.19.2), MR (0.1.10.2), Build (0.3.3.8) and Refine (0.2.35.0). Each passes the next a standard file: a merged MTZ with Table 1, a placed model with a phased MTZ, a built model, and finally the refined model with maps and validation. The boxes in each column list the main steps of that program; filled circles mark steps that run as WebGPU compute kernels and open circles steps that run on the CPU or in Web Workers. Process finds spots by dispersion and indexes them by projection FFT, refines the geometry and a scan-varying orientation, assigns the Bravais lattice by probability, integrates with Gaussian profiles, determines the Laue and space groups, and scales and merges the data under an error model. MR uses the search model as supplied, with residues of pLDDT < 70 moved to a reserve; it estimates the number of copies from the Matthews coefficient and the self-rotation function, runs a rotation function scored by correlation on E² and an exact translation function at every grid point, then refines packing and rigid bodies and tests tNCS and alternative space groups. Build sculpts the model to the target sequence, combines density modification with phase combination, traces the main chain with Cα, residue-type and fragment networks, and docks the sequence by log-odds; the grid box closes gaps and side chains are placed by rotamer. Refine computes structure factors and gradients by direct summation, models bulk solvent and anisotropic scaling, uses a maximum-likelihood target with σ_A_ and an adaptive X-ray weight, and refines coordinates, B factors and occupancies with riding hydrogens. Waters are validated on half sets, rounds of the rebuilding agent make real-space edits referred to R_free_, and maps, validation and ligands complete the model. The score that decides each step is shown at the foot of its column: R_meas_, CC_½_ and I/σ for Process; weighted CC and TFZ for MR; R_free_ and the fraction of Cα within 1 Å for Build; and R_free_ at target geometry for Refine. The bottom panel shows the shared engine: WebGPU kernels handle pixels, searches and structure factors with nothing to install, and each kernel has a CPU twin that performs the same arithmetic in float64, for checks and for machines without a GPU. Web Workers run tracing, docking, the grid box and water validation. The Pipeline chains the four programs and gives each decision a probability of running, warning or stopping.

### Process

Sextant Process takes HDF5, IMG, SFRM and CBF images (including compressed and archived data) to scaled and merged reflections; the agent adds new detector formats on request by generating the required decoding routines. Process provides space-group selection, resolution estimation, twinning, tNCS, anisotropy, anomalous-signal and radiation-damage analyses, and checks the unit cell against common crystallization contaminants in ContaBase^13^ (Supplementary Fig. S1). On a thaumatin data set, its resolution limit and merging statistics agreed with reference processing (Methods). Benchmarking against data sets from ProteinDiffraction.org also revealed defects that merging statistics alone did not show, and the agent corrected them. Integration of a 1,200-image Eiger data set initially took 11.5 min because images were decoded on the CPU; the agent moved decoding to parallel Web Workers feeding the GPU, cutting integration to about 100 s with an R_meas_ comparable to the deposited one. In another case, discrepant mosaicity estimates exposed an error in the geometric treatment of the rotation profile, which the agent traced to the underlying calculation and corrected (Supplementary Fig. S2). Comparisons with experimental data can therefore guide the agent beyond performance optimization, to the correction of algorithmic errors.

### Molecular replacement

Sextant MR separates rotation and translation searches in the conventional way^14^, sampling orientations on a super-Fibonacci grid^15^ and evaluating the translation function explicitly at every grid point rather than by FFT (Supplementary Fig. S3). This allows the normalization to be recomputed at each translation and previously placed copies to be included directly, at a cost of 10 –10¹¹ terms per search. On thaumatin, MR found the correct solution, including the correct enantiomorphic space group, with both a sequence-identical and a 52%-identity search model. On an initial panel of 18 structures it placed the search model in 14 cases (Supplementary Fig. S4). These tests showed that the Matthews coefficient^16^ alone is unreliable for unusual compositions: for β-galactosidase (PDB 8FAA), with 16 copies in the asymmetric unit, several copy numbers were about equally probable (P ≈ 9%). MR therefore also computes a self-rotation function and a native Patterson and chooses the number of copies most consistent with the non-crystallographic symmetry, combined with the empirical PDB prior on solvent content implemented in cctbx^17^.

### Build

Sextant Build combines a Cα detector, a residue-type classifier, chain tracing, sequence docking and the shared refinement engine. It was the most difficult instrument: the first version failed to build a meaningful thaumatin model, and self-testing showed that it relied too heavily on local density and lacked sequence-aware editing and density modification. After successive changes, version 0.3.0 built 205 thaumatin residues, 199 with the correct sequence and all within 1 Å of the deposited model. On five PDB entries solved with homologous search models (64–97% identity; Fig. 2), Build starting from the placed MR model recovered 86–99% of deposited Cα atoms in 1–10 fragments (R_free_ 24.9–35.8%), with the best results for close homologues. Building from the MR map alone recovered 53–89% of Cα atoms in 11–78 fragments (R_free_ 40–49%): Build finds much of the fold but does not yet produce a connected, correctly sequenced chain without a starting model.

**Figure 2.**
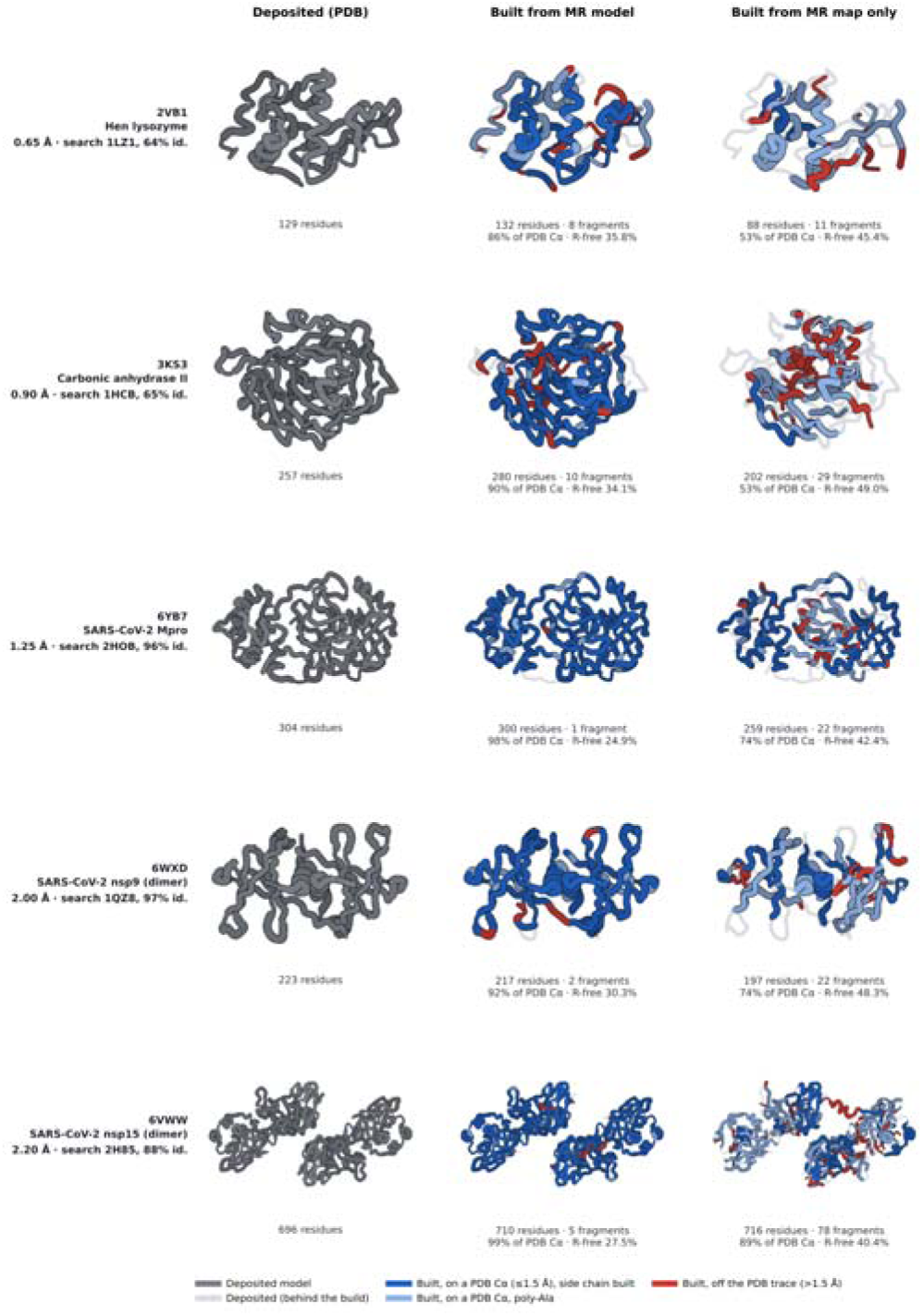
Automated model building by Sextant Build on five PDB data sets. Each row is one deposited data set, solved from its deposited structure factors. The search model and its sequence identity to the target are given at left: hen lysozyme 2VB1 (0.65 Å; search model 1LZ1, 64% identity), carbonic anhydrase II 3KS3 (0.90 Å; 1HCB, 65%), SARS-CoV-2 main protease 6YB7 (1.25 Å; 2HOB, 96%), the SARS-CoV-2 nsp9 dimer 6WXD (2.00 Å; 1QZ8, 97%) and the SARS-CoV-2 nsp15 dimer 6VWW (2.20 Å; 2H85, 88%). Left, the deposited model (dark grey); middle, the model built from the MR solution; right, the model built from the MR map alone. In both built columns the deposited trace is drawn in light grey behind the build. Built residues are coloured by agreement with the deposited structure: dark blue, Cα within 1.5 Å of a deposited Cα with the side chain built; light blue, Cα within 1.5 Å but built as poly-Ala; red, trace more than 1.5 Å from the deposited one. Below each model: residues built, chain fragments, fraction of deposited Cα atoms recovered within 1.5 Å, and R_free_ after building and refinement.

### Refine

Sextant Refine refines coordinates, atomic displacement parameters and occupancies against a maximum-likelihood X-ray target with geometric restraints from GeoStd (https://github.com/phenix-project/geostd) and Engh and Huber^18^, form factors from the International Tables^19^, bulk-solvent correction, automatic choice of the B-factor model and water placement. Calculated structure factors agreed with Gemmi^20^ within R = 4 × 10 to 1.6 × 10 , and analytical gradients with finite differences in all tests. On thaumatin processed by Sextant Process and placed by Sextant MR, Refine reached R_free_ 21.8% in 432 s, so that the whole determination, from raw images to refined model, ran within Sextant on one GPU.

### Validation on independent structure sets

To test MR and Refine beyond the development cases, we used two independent sets of PDB entries (Fig. 3; Methods). With the deposited chain as the search model, a positive control that isolates the search from model quality, Sextant MR placed all copies correctly in 97 of 100 entries with one to three copies in the asymmetric unit, deciding the space group and the number of copies itself (median wall time 15.6 s); two of the three failures had a known cause (twinning in 3KT5; copies of different conformation in 6EY5). Re-refinement of 50 deposited structures from their deposited coordinates, with one automatic protocol for all, gave an R_free_ within one percentage point of the deposited value in 23 of the 48 entries that report one, and equal or lower in 17 (median difference +0.5 points). The difference grew from a median of 0.0 below 1.3 Å to +1.3 points at 2.0–3.0 Å, where deposited models often benefited from manual adjustment, and geometry remained in the usual range. These tests establish the core as a validated base for the applications described next; they were not designed to rank Sextant against established programs.

**Figure 3.**
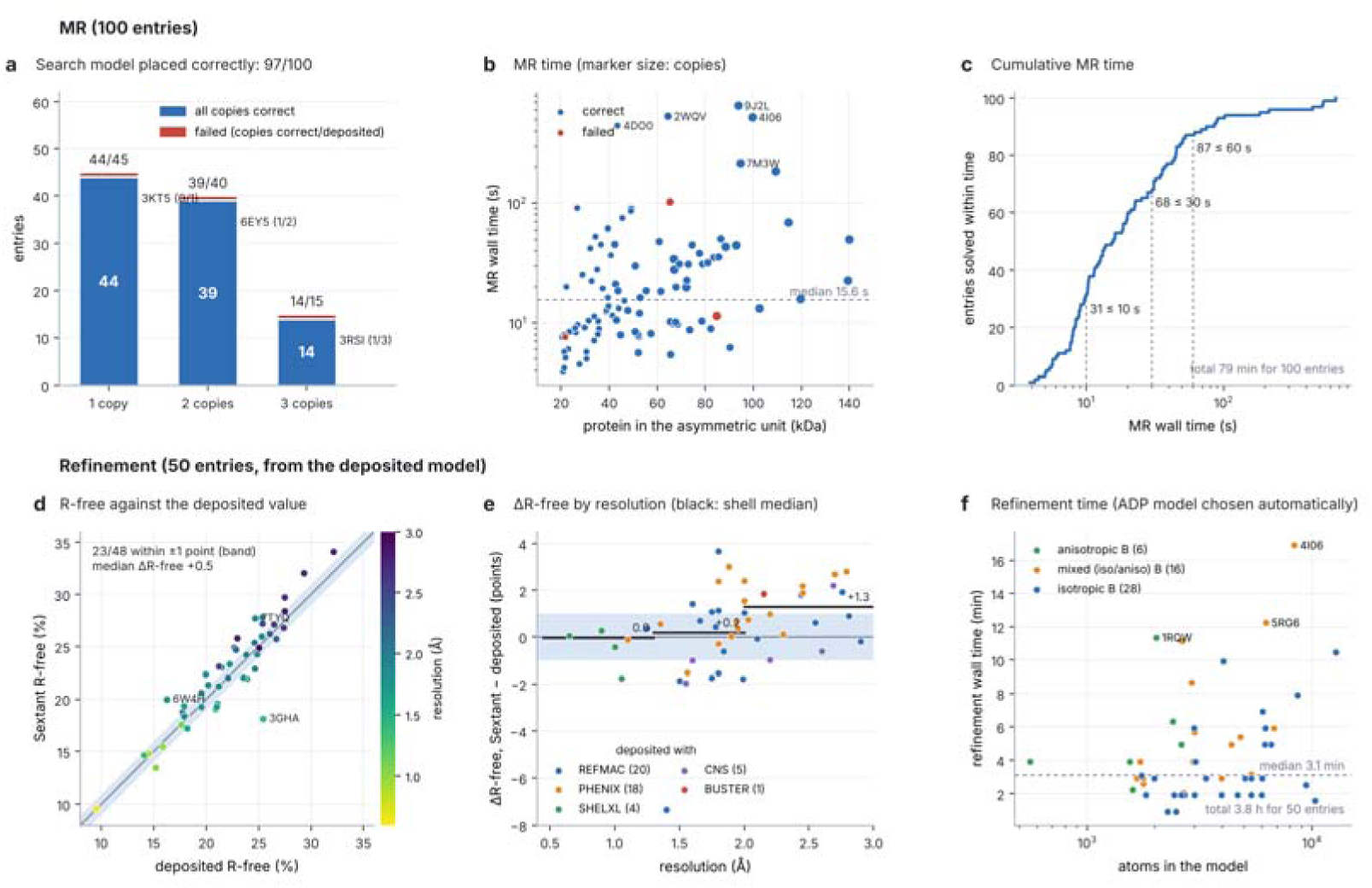
Benchmark of Sextant MR and Sextant Refine on independent structure sets (single run). **(a)** Molecular replacement of 100 PDB entries (20–50 kDa per chain, one to three copies in the asymmetric unit) using the deposited chain as the search model. Bars show entries with all copies placed correctly (blue) or not (red), by number of copies; 97 of 100 were solved. The failures were 3KT5 (twinned, 0/1), 6EY5 (1/2; the copies differ in conformation) and 3RSI (1/3). **(b)** MR wall time against the protein mass in the asymmetric unit; marker size gives the number of copies, the dashed line the median (15.6 s), and the five slowest entries are labelled. **(c)** Cumulative number of entries solved within a given time: 31 within 10 s, 68 within 30 s and 87 within 60 s; 79 min in total. **(d–f)** Refinement of 50 deposited models against their deposited data. **(d)** Sextant R_free_ against the deposited R_free_ for the 48 entries that report one, coloured by resolution; the band marks ±1 percentage point. **(e)** Difference in R_free_ (Sextant − deposited) by resolution, coloured by the program used for the deposited refinement; black lines are the medians per resolution shell. **(f)** Refinement wall time against the number of atoms, coloured by the B-factor model chosen automatically; median 3.1 min, 3.8 h in total. All runs used Sextant MR 0.1.11.1 and Sextant Refine 0.2.35.0 in a browser on a single workstation GPU (WebGPU; NVIDIA Lovelace architecture).

### Correcting models: an agent-optimized global backbone search

Much of the remaining difference between refined and deposited models came not from the minimizer but from local errors that a crystallographer fixes by hand: wrong rotamers, flipped peptides, incomplete side chains, misplaced waters and missing residues. We therefore had the development agent add to Sextant Refine a rebuilding agent that works through the model as a crystallographer does. It is rule-based and deterministic, uses no language model and runs locally. It scans the 2mF_o_−DF_c_ and mF_o_−DF_c_ maps residue by residue, keeps a local correction only when both density fit and geometry improve, and refines accepted changes in reciprocal space; R_free_ acts as referee: any round that raises it is reverted, and the protocol stops when a kept round gains less than 0.15 percentage points. Every change is recorded for review.

The rebuilding agent fixed local errors but could not repair misplaced main-chain segments: a loop or terminus built in the wrong density stays trapped in a wrong minimum that side-chain fitting and peptide flips cannot escape. Simulated annealing^21,22^ moved a displaced thaumatin loop (4.4 Å from its deposited conformation) only to 2.4 Å, still outside the density, and gradient real-space refinement barely moved it (Fig. 4). These errors required a global search over backbone conformations, which we implemented as a GPU grid box. It rebuilds a short segment residue by residue from the last well-placed residue, trying every allowed φ/ψ combination of a 30° Ramachandran library, scoring partial conformers by density fit, clashes with the crystal (including symmetry mates, added after a segment was once built into a neighbour’s density) and closure to the next anchor, and keeping the best candidates in a beam. Each residue is one GPU dispatch, so a search takes seconds. From the same wrong start, the grid box recovered the thaumatin loop to 0.4 Å, at the full density level (Fig. 4).

**Figure 4.**
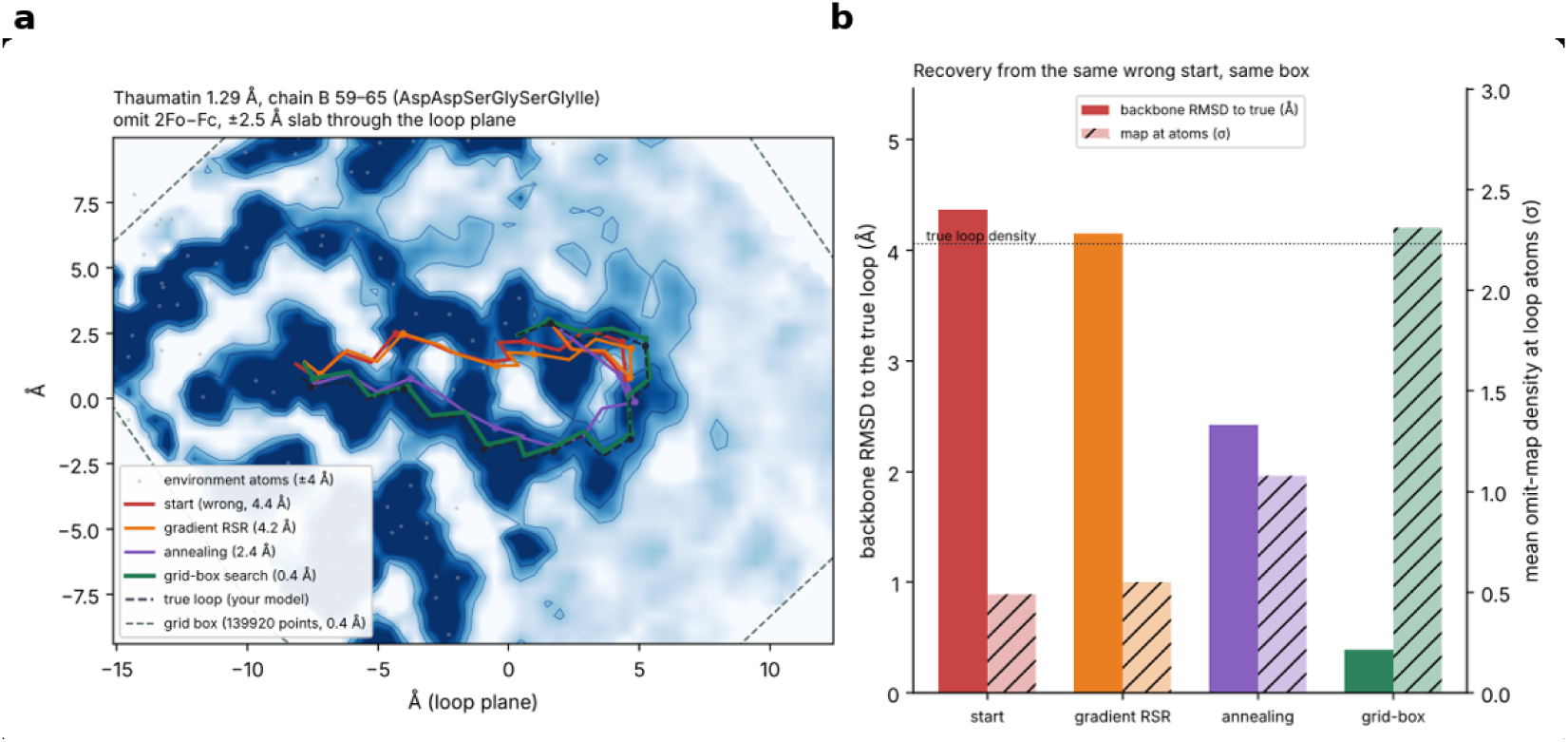
The grid box recovers a loop that local refinement and simulated annealing cannot. Thaumatin chain B residues 59–65 (Asp-Asp-Ser-Gly-Ser-Gly-Ile; 1.29 Å) were moved to a wrong conformation 4.4 Å backbone RMSD from the deposited one and rebuilt by three methods from the same start and within the same box. **(a)** Omit 2F_o_−F_c_ map as a ±2.5 Å slab through the plane of the loop, with surrounding atoms within 4 Å as grey dots. Deposited loop, dashed black; wrong start, red; gradient real-space refinement, orange (4.2 Å); simulated annealing, purple (2.4 Å); grid-box search, green (0.4 Å). The dashed grey outline marks the grid box (139,920 points, 0.4 Å spacing). **(b)** Backbone RMSD to the deposited loop (solid bars, left axis) and mean omit-map density at the loop atoms (hatched bars, right axis). The dotted line marks the density at the deposited loop (≈2.25σ); only the grid-box conformation reaches it (≈2.3σ).

### Benchmark-driven self-optimization

The first grid-box implementation (Refine 0.2.32.0) worked, but its parameters had been chosen ad hoc. We asked the development agent to optimize them against a benchmark that it built and scored itself: 116 segments of 3–12 residues omitted from eight PDB entries, tested for beam width, angular step, anchor placement, building direction and ranking score (Methods). The benchmark revealed non-intuitive trade-offs. A 20° grid cost 2.5 times more and recovered fewer long segments; a beam of 1,000 matched 3,000 for short segments at about 40% of the cost; and for longer segments, building from both ends outperformed N→C building at equal cost (81% against 62% for nine to ten residues). The agent adopted a length-dependent rule and evaluated it once on 121 held-out segments, where Refine 0.2.33.0 raised the fraction with a correct conformer among the top five from 65% to 70%, and among all retained candidates from 74% to 80%; top-ranked accuracy stayed at 55%. The improved search thus raised the chance of finding the right backbone, whereas ranking it first remains the harder problem. The same cycle of automated test generation, parameter exploration and held-out evaluation was also applied to ligand placement (below).

### A representative case: an AlphaFold loop predicted in the wrong place

AlphaFold models of the target sequence are now common starting points^23,24^, but their low-confidence regions can differ substantially from the crystal. In SG418 (PDB 12OA; one of the eight benchmark entries), the 366-residue AlphaFold model had a mean pLDDT of 88.5, but a 25-residue loop (262–286; pLDDT < 70) was misplaced by up to 12 Å (Fig. 5). Sextant kept all 39 residues with pLDDT < 70 as zero-occupancy reserve atoms, preserving sequence and chain continuity while excluding them from MR and structure-factor calculation. MR placed two copies in P2_1_2_1_2, and after initial refinement R_free_ was 37.8%. The rebuilding agent of Sextant Refine 0.2.35.0 then rebuilt the region without manual intervention: for each reserve segment it tries switching it on if it already fits, copying it from an NCS mate, a whole-loop grid-box search, growing it from well-fitting anchors, or leaving it flagged for the user. The grid box placed the loop in chain B in round 3, and the agent copied it to chain A by NCS in round 4. After 10 rounds R_free_ was 24.9% (24.7% after final refinement), 360 of 367 and 360 of 369 residues were within 1 Å of the deposited Cα positions, and all 25 loop residues in both chains were within 1 Å, against none after MR and refinement alone.

**Figure 5.**
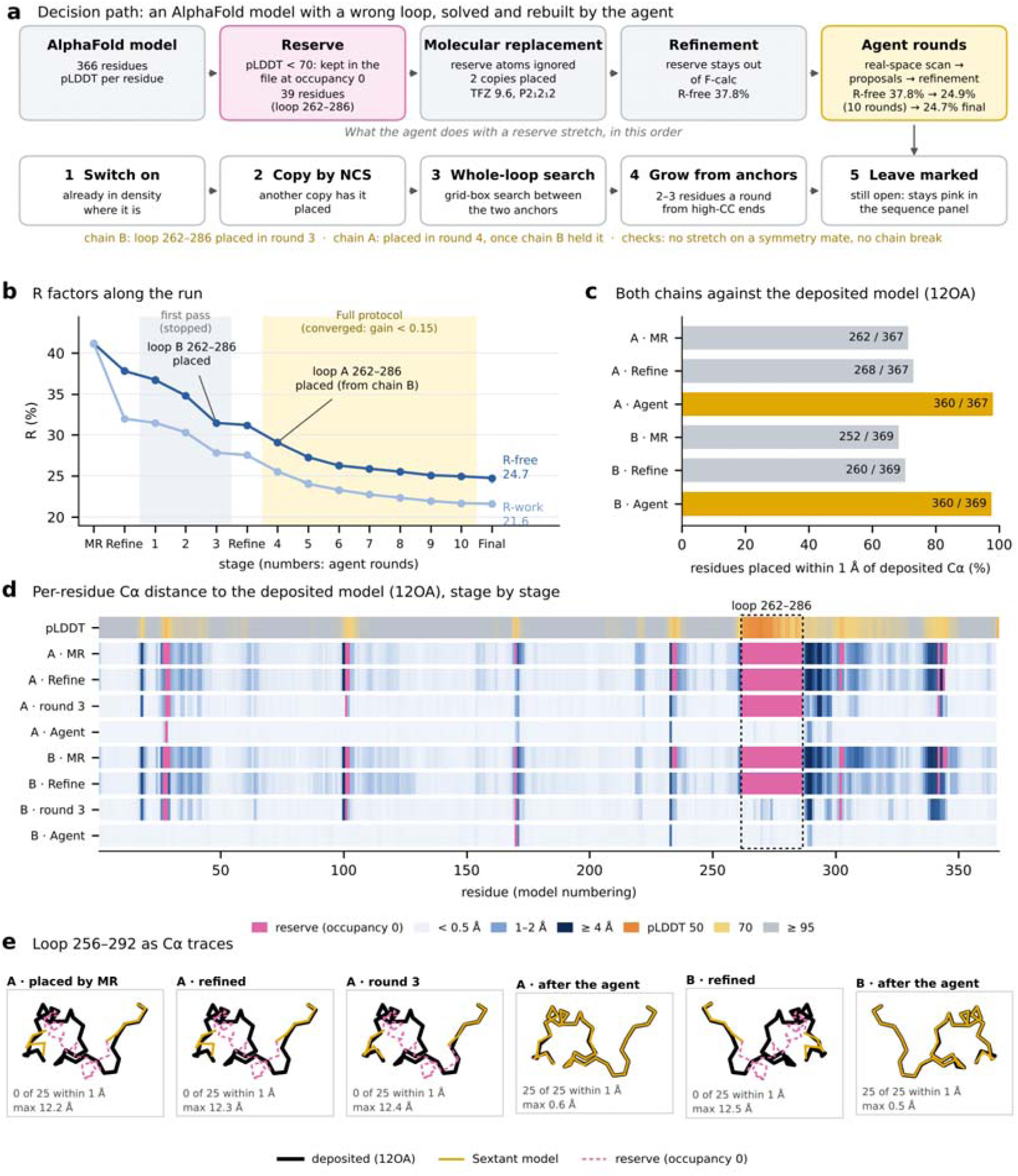
Autonomous rebuilding of a wrong loop in an AlphaFold search model (SG418, PDB 12OA). **(a)** Decision path from the AlphaFold model to the final structure. Residues with pLDDT < 70 (39, including loop 262– 286) are kept in the file at occupancy 0 as a reserve. MR ignores the reserve and places two copies in P2_1_2_1_2 (TFZ 9.6); refinement keeps the reserve out of the structure-factor calculation (R_free_ 37.8%). The rebuilding agent then works in rounds (real-space scan, proposals, reciprocal-space refinement); over 10 rounds R_free_ falls to 24.9%, and to 24.7% after final refinement. The bottom row shows the five actions tried, in order, for each reserve segment. The loop was placed in chain B in round 3 and copied to chain A in round 4. **(b)** R_work_ (light blue) and R_free_ (dark blue) along the run. The first pass (rounds 1–3, grey) was stopped after loop B was placed; the full protocol (rounds 4–10, yellow) converged when a kept round gained less than 0.15 points. **(c)** Residues within 1 Å of the deposited Cα positions after MR, refinement and the agent: chain A 262, 268 and 360 of 367; chain B 252, 260 and 360 of 369. **(d)** Per-residue Cα distance to the deposited model at each stage, from < 0.5 Å (pale blue) to ≥ 4 Å (dark blue); reserve residues in pink. The top track shows the AlphaFold pLDDT; the dashed box marks loop 262–286. **(e)** Cα traces of residues 256–292 (Sextant model, yellow; reserve atoms, pink dashed) superposed on the deposited structure (black). After MR, refinement and round 3, none of the 25 loop residues of chain A is within 1 Å (maximum deviation 12.2–12.4 Å); after the agent, all 25 are within 1 Å in both chains.

### Fragment screening: instruments generated from natural-language requests

With the core operations available as shared modules, the agent could build new instruments by recombining them. Sextant Events applies the approach introduced by PanDDA^25^ to multi-data-set fragment screening: it models the expected density from ground-state data sets, finds statistically significant local deviations (Z-maps) and calculates background-corrected event maps that reveal weakly bound ligands. Whereas PanDDA relies on external programs for modelling, refinement and inspection^6,7,9^, Sextant Events performs detection, ligand fitting, scoring, refinement and figure generation in one GPU workflow with no external dependencies. Its event detection follows PanDDA and PanDDA 2 (https://github.com/ConorFWild/pandda_2_gemmi), so the published campaigns modelled with these methods provide a direct reference. We tested it on two published campaigns that challenge event detection in different ways.

### SARS-CoV-2 Mac1

In the macrodomain campaign^26^ (153 data sets, P4_3_), Sextant Events found, in less than 10 min, an event within 4 Å of the deposited ligand for 110 of the 117 modelled fragments, and its background-density correction agreed with PanDDA’s (r = 0.98 for 1 − BDC), showing that its Z-map statistics and event maps reproduce the reference method. Fitted blind into these events from randomized torsions, the soaked compound reproduced the deposited pose within 2 Å in 82 cases (75%; median heavy-atom RMSD 0.90 Å) and the fit score ranked the true site first among the strongest events of the data set in 77 cases (Fig. 6). In the 28 discordant cases the fragment was placed in the right density but the rigid fit was flipped about the ring axis or shifted along the density. To mimic cocktail soaks, we generated Sextant MixedLigands from a natural-language request: it fits the soaked compound and four decoys into each event and ranks them. The soaked compound ranked first in 85% of events (20% expected by chance), and the confidence margin was well calibrated: with a margin of 0.08 or more, the top compound was correct in 97% of events (Supplementary Fig. S5). Sextant can therefore find, place and identify bound fragments across a campaign without manual intervention, while flagging the minority of calls that still need a crystallographer’s review.

**Figure 6.**
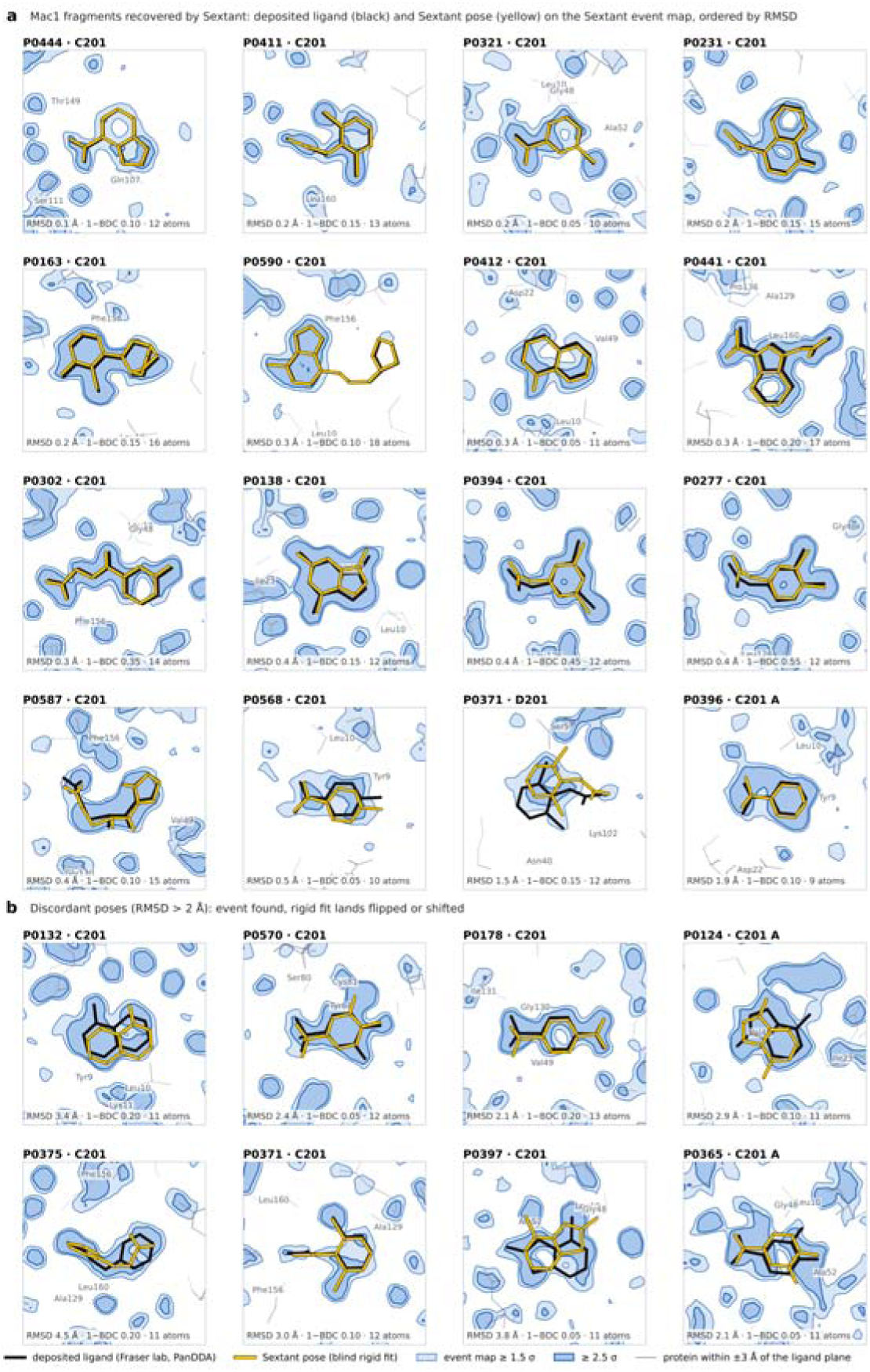
Fragment poses recovered by Sextant Events from the SARS-CoV-2 Mac1 screen (P4_3_ crystal form). Each panel shows one ligand event as a slab through the ligand plane of the Sextant event map (background-corrected density) contoured at 1.5σ (light blue) and 2.5σ (dark blue). The deposited model, built from PanDDA events, is in black; the pose fitted blind by Sextant (rigid fit of the dictionary compound into the event, without the deposited coordinates) is in yellow. Protein atoms within ±3 Å of the ligand plane are drawn as thin grey lines, with nearby residues labelled. Panel titles give the data set and ligand residue; the bottom line gives the heavy-atom RMSD between the Sextant and deposited poses, the 1 − BDC of the event and the number of heavy atoms. **(a)** Sixteen recovered poses, ordered by RMSD (0.1–1.9 Å), covering the main fragment sites, including the adenine subsite (Asp22, Ile23, Val49, Phe156) and the phosphate tunnel (Gly48, Ala129, Leu160), and events with 1 − BDC as low as 0.05. **(b)** Eight of the 28 discordant poses (RMSD 2.1–4.5 Å). In every case Sextant found the event and placed the fragment in the right density, but the rigid fit was flipped about the ring axis or shifted along the density. The figure was generated by Sextant Events.

### SARS-CoV-2 NSP15

The NSP15 campaign^27^ (503 data sets, P6_3_) is difficult for pan-data-set detection. Every model contains a buffer citrate in the catalytic pocket, flexible regions around the active site make the density highly variable, and a fragment that binds there replaces the citrate, so its density overlaps a region already occupied in the model rather than appearing as new density. The general-purpose Events found 15,134 Z-map events in 376 data sets in 31 min, and fitting the soaked compounds recovered 30 of the 38 deposited ligand copies with no matches among 114 decoy placements (Supplementary Fig. S6). For the active site, we asked the agent to detect where the expected citrate density had been depleted. The resulting instrument, Sextant Events – NSP15 Active Site, combines four signals at the citrate atoms (negative Z-scores, negative difference density, occupancy relative to the ground state and relative B factor) into a robust citrate-loss score that separates genuine displacement from poor data or disorder (Methods). Ranked by this score for the chain-B site, all 10 published active-site hits were among the 15 most depleted data sets, and six further data sets showed a similar signature. In one of them, NSP15_B-x0220 (2.25 Å), refinement of the deposited model had absorbed the missing citrate into its B factor (136 Å², against 71 Å² for the surrounding protein); constraining that B factor revealed −4.8σ difference density on the citrate, and after its removal the soaked fragment refined into continuous density stacked against Tyr342 (Fig. 7). Together, the two campaigns show how agent-developed software can extend analysis beyond a predefined workflow: the agent did not simply automate an existing procedure, but used the limitation exposed by the NSP15 data to develop a site-specific detection strategy, turning an observation in the data into an analytical method without the researcher writing the application.

**Figure 7.**
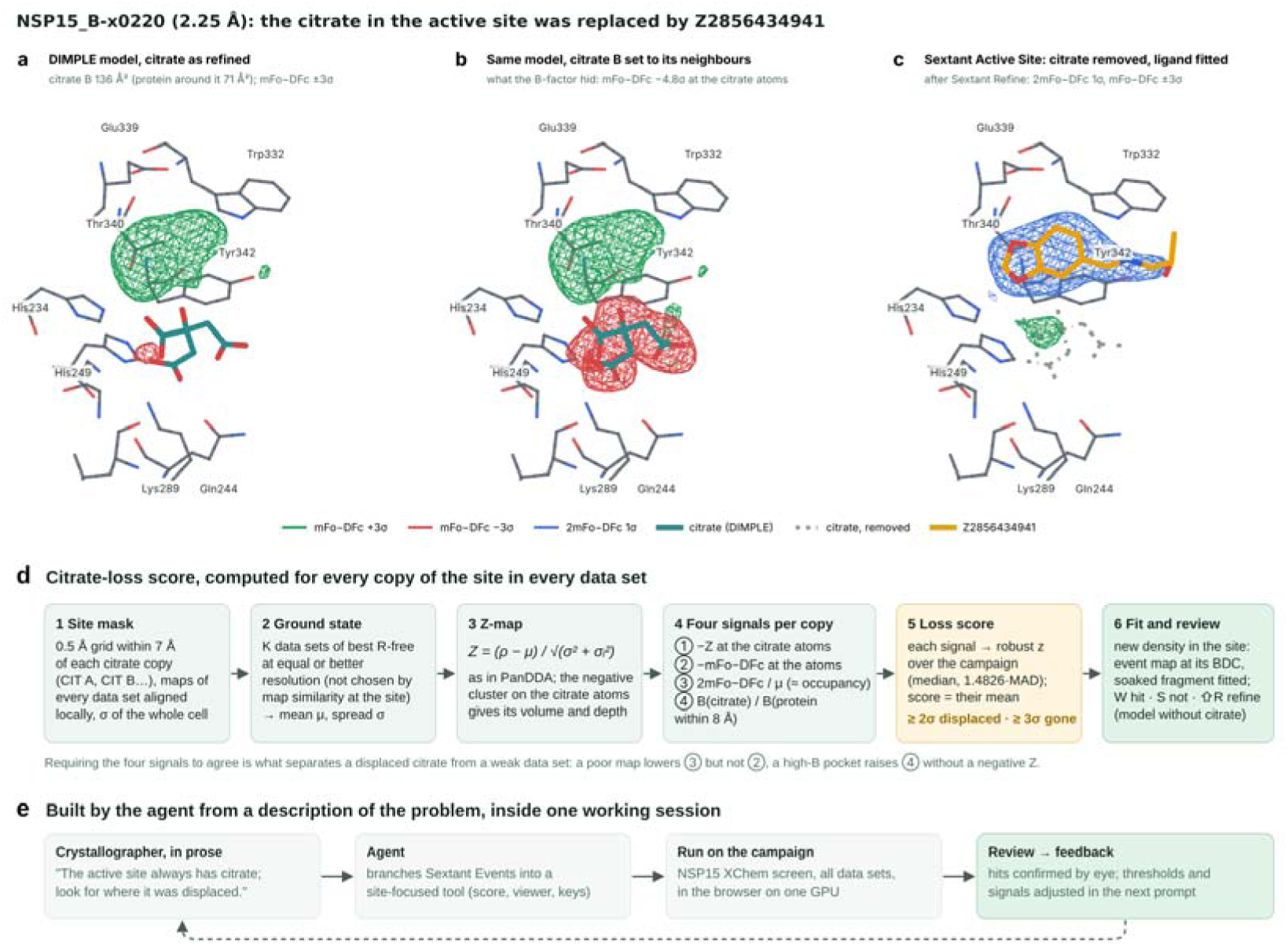
A fragment found through the citrate it displaced: NSP15_B-x0220. In the NSP15 crystals every active site holds a citrate from the crystallization buffer, and every model of the campaign includes it. In data set NSP15_B-x0220 (2.25 Å), soaked with Z2856434941, the chain-B citrate had been replaced by the fragment. All structural panels show the same view of the chain-B active site. **(a)** The deposited (DIMPLE) model, with the citrate as refined: refinement absorbed the missing molecule into its B factor (136 Å² for the citrate, against 71 Å² for the protein within 8 Å), and the mF_o_−DF_c_ map (±3σ) shows positive density beside the citrate and almost none on it. **(b)** The same model with the citrate B factor set to that of its neighbours: the difference map now shows −4.8σ on the citrate atoms (red). **(c)** After removal of the citrate, Z2856434941 was fitted and refined with Sextant Refine. The 2mF_o_−DF_c_ map (1σ, blue) covers the fragment, which stacks against Tyr342 between Trp332 and His234/His249; the dotted grey outline marks the removed citrate. Green, mF_o_−DF_c_ +3σ; red, mF_o_−DF_c_ −3σ; blue, 2mF_o_−DF_c_ 1σ; teal, citrate; orange, Z2856434941. **(d)** Citrate-loss score for every copy of the site in every data set of the campaign. **(e)** How the instrument was built: the crystallographer stated the problem in prose (“The active site always has citrate; look for where it was displaced”), the agent branched Sextant Events into a site-focused instrument and ran it on all 503 data sets in the browser on a single GPU; hits were confirmed by eye, and the thresholds and signals were adjusted in the next request.

### PDB-scale ligand reassessment improves ligand placement

Sextant Batch automates ligand identification and placement across fragment campaigns, combining data-set management, MR, ligand fitting and refinement in one workflow. On 354 Zika virus NS2B–NS3 data sets from Fragalysis, it processed the campaign in about 4.9 h and recovered 72% of the ligands modelled by crystallographers. To understand the failures, we needed a large benchmark of ligand poses known to be supported by experimental data, and the agent built Sextant Survey to reassess ligands deposited in the PDB.

Sextant Survey re-examined 88,101 ligands across 44,752 X-ray structures. Each ligand was judged against its own omit map, recalculated from the deposited structure factors, by a judge calibrated against blind assessments by crystallographers and tested with deliberately misplaced decoys, of which it classified 99.7% as doubtful and only 0.016% as supported (Methods). Of the deposited ligands, 69,974 (79.4%) were supported by the data, 12,001 (13.6%) ambiguous and 6,126 (7.0%) doubtful (Supplementary Fig. S7). The verdicts agreed with features the judge never used. Supported ligands showed sharp hydrogen-bond peaks near 2.9 Å for ligand O···protein N and 2.65 Å for O···O, whereas ambiguous and doubtful ligands lost these peaks (Fig. 8), and supported ligands made more hydrogen bonds with the protein (7.3% of contacts, against 6.7% and 5.9%). This was not an effect of resolution: the peak of supported ligands narrowed at better resolution but persisted at the worst, whereas doubtful ligands showed no peak even in the best resolution quintile (Fig. 9): a doubtful ligand at 1.6 Å looks like a supported one at worse than 2.5 Å. Sextant Survey differs from previous large-scale assessments in three respects. Earlier surveys and validation tools, such as the wwPDB validation reports, Twilight and VHELIBS^28–30^, mostly scored ligands against maps computed with the ligand present, or used per-atom density support^31^; such maps carry model bias that can make an unsupported ligand look acceptable^32^, whereas Survey judged each ligand against its own omit map. Instead of fixed RSCC or RSR thresholds, its judge was calibrated against crystallographers and tested with decoys, so its verdicts have a measured error rate. And the survey did not stop at diagnosis^32,33^: its verdicts were used to build a benchmark that improved Sextant’s own ligand search.

**Figure 8.**
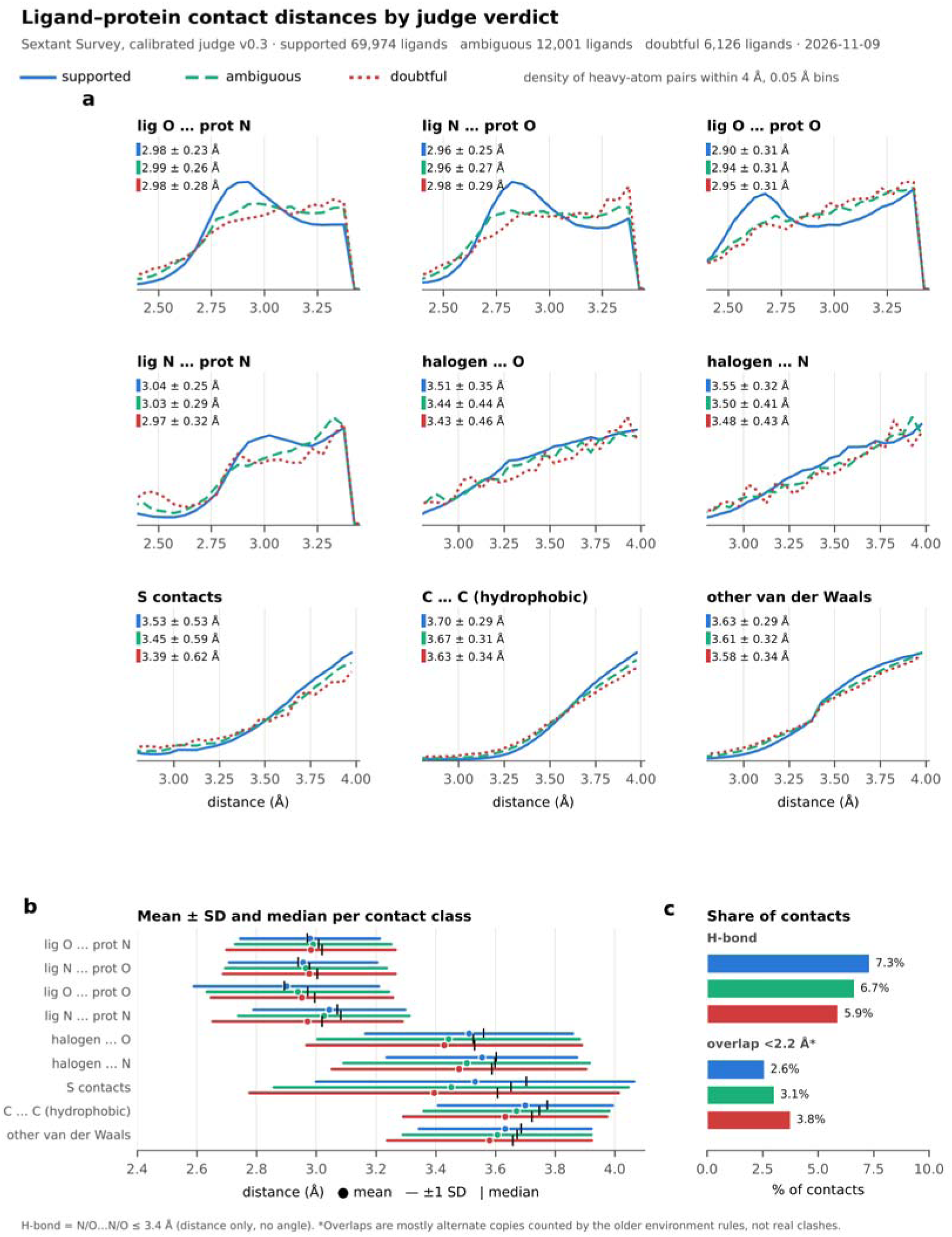
Ligand–protein contact distances by verdict of the Sextant Survey judge. The analysis covers 88,101 PDB ligands classified by the calibrated judge (v0.3) as supported by the density (69,974; blue, solid), ambiguous (12,001; green, dashed) or doubtful (6,126; red, dotted). All heavy-atom pairs between ligand and protein within 4 Å were counted. **(a)** Distance distributions (density per 0.05 Å bin) for nine contact classes; inset values give the mean ± s.d. for each verdict. The four polar classes are cut at 3.4 Å, the hydrogen-bond limit. For supported ligands they show a clear hydrogen-bond peak, near 2.9 Å for O···N, 2.85 Å for N···O and 2.65 Å for O···O (the last consistent with short, charged hydrogen bonds such as those of carboxylates). Ambiguous and doubtful ligands lose this peak, and their distributions are flatter and pile up towards the cut-off. The halogen, sulfur, hydrophobic C···C and other van der Waals contacts rise steadily towards 4 Å and differ little between verdicts. **(b)** Mean (dot), ±1 s.d. (bar) and median (tick) for each contact class and verdict. The means differ by only 0.01–0.14 Å; the difference between verdicts lies in the shape of the distributions, with wider spreads for doubtful ligands and, in the non-polar classes, shorter means. **(c)** Share of contacts that are hydrogen bonds (top) or overlaps shorter than 2.2 Å (bottom). Hydrogen bonds are defined by distance only (N/O···N/O ≤ 3.4 Å, no angle criterion). Overlaps are mostly pairs of alternate conformations counted by the older environment rules rather than real clashes.

**Figure 9.**
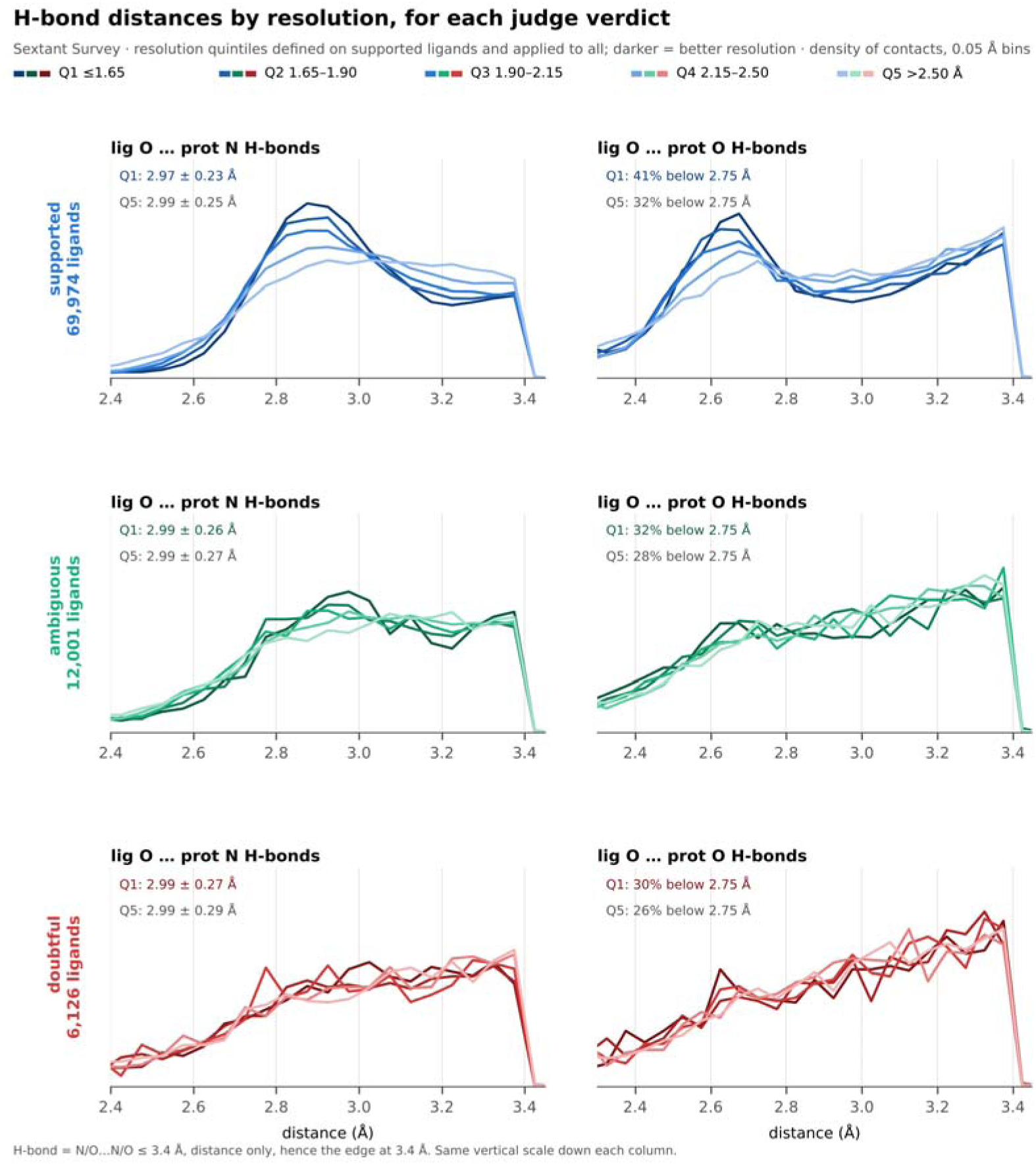
Ligand–protein hydrogen-bond distances by resolution, for each verdict. Rows: supported (69,974 ligands, blue), ambiguous (12,001, green) and doubtful (6,126, red). Columns: ligand O···protein N (left) and ligand O···protein O (right) hydrogen bonds. Curves give the density of contacts per 0.05 Å bin, split into resolution quintiles defined on the supported ligands and applied to all verdicts (Q1 ≤ 1.65 Å, Q2 1.65–1.90 Å, Q3 1.90–2.15 Å, Q4 2.15–2.50 Å, Q5 > 2.50 Å; darker is better resolution). The vertical scale is the same down each column. For O···N, the mean is 2.97 ± 0.23 Å in Q1 and 2.99 ± 0.25 Å in Q5 for supported ligands, against 2.99 ± 0.26–0.29 Å for ambiguous and doubtful ligands. The sharp drop at 3.4 Å follows from the distance-only hydrogen-bond definition.

From the supported structures we assembled a benchmark of 1,936 protein–ligand complexes and re-ran Sextant’s ligand search on each without access to the deposited pose (Methods). With its original settings, Sextant ranked a correct pose (within 2 Å) first in 87.2% of cases, but only 61% for ligands with more than 10 rotatable bonds. Failures came mainly from not generating the right conformation rather than from ranking it, and a learned re-ranking model gained only 0.6 points. We therefore directed the agent to change the search rather than the score. Rigid ligands were already placed accurately and gained little from a wider search, whereas flexible ligands needed broader exploration. Tuning on one subset and testing once on 946 held-out cases, it adopted a flexibility-dependent policy (the original search up to six rotatable bonds, an expanded search beyond), which raised top-ranked accuracy from 87.4% to 92.9%, and from 60.7% to 81.4% for the most flexible ligands, with the extra cost confined to them. Incorporated into Sextant Refine, the policy raised accuracy on the full benchmark from 87.2% to 92.7%, and calibrated confidence scores separated high-confidence placements (99% correct) from those needing inspection. These results close a data-driven improvement cycle. Batch showed that automated ligand placement is feasible at campaign scale; Survey provided an independently assessed, PDB-scale benchmark of ligand-binding evidence; and the benchmark allowed the agent to identify the main limitation of ligand fitting and fix it by allocating computational effort according to ligand flexibility, rather than by building a more complex score. Experimental data reassessed by one instrument thus improved another.

### Further instruments generated on request

The same process produced other instruments that are released with the suite but not evaluated in this paper: Sextant Phasing for single-wavelength anomalous diffraction (SAD) phasing; Sextant Beamline Summary, which follows and processes data sets while they are collected at a synchrotron beamline; Sextant Refine EM, for real-space refinement against cryo-EM maps; and Sextant Cloud, which turns ensembles of crystallographic fragments and ligands into pharmacophore probability clouds for the selection of purchasable compounds. Each started as a natural-language request and reuses the shared modules, and each carries its own validation record; none should be assumed to be reliable until it has been tested on a benchmark relevant to its task.

## Discussion

Sextant demonstrates a different approach to scientific software. Instead of relying only on fixed programs maintained through conventional development cycles, researchers can specify an analytical problem and have an AI agent generate an instrument for it, which is then assessed against experimental data and independent reference programs.

The four core instruments show that this approach is feasible across a complex workflow: Process, MR, Build and Refine involve distinct mathematical and computational problems, yet share one browser-based architecture. Their validation also shows where they stand: MR and high-resolution refinement agree closely with deposited results, whereas model building from maps alone and refinement at lower resolution still need improvement. Agent-generated software should not be trusted simply because it runs: each instrument requires explicit validation, and its limitations must remain visible.

The main value of the approach, however, lies in what a validated, regenerable core makes possible. Capabilities that would normally require substantial development time, such as the global backbone search added to refinement, the use of standardized restrictions in all processing steps, the fragment-screening workflows and the detection of binding through the displacement of a buffer molecule, were produced by extending existing modules, and the agent optimized its own additions against automatically generated benchmarks with held-out evaluation. Sextant Survey extends agent-generated software from automation to large-scale reassessment: it interrogated deposited data for more than 88,000 ligands, produced a resource useful beyond the software itself, and generated a benchmark that improved the instrument that created it.

Beyond individual analyses, the same combination of an AI agent environment (here, Claude) and Sextant could organize the full lifetime record of a macromolecular crystallography (MX) laboratory or company. Every data set would be identified from its own content: collection metadata from the image headers, crystal form from unit cell and space group, the protein by cell matching and fast molecular replacement against known targets, and any bound ligand through event detection. Each data set would then be linked to its processing history, models and refinement results, and correlated with other experimental records such as constructs, compounds and biophysical assays. Such a catalogue would let researchers search their data by scientific characteristics, for example all data sets of a target better than 2 Å with density in a given pocket. It would also produce standardized reports and analyses across campaigns and turn historical data into curated training sets for machine learning. Archived campaigns could also be reanalyzed with current methods to recover hits that were missed at the time. Because Sextant runs locally, this organization could take place inside an institution, without the data leaving it.

Open distribution is integral to this model. Because each instrument is released with its source code, specification and validation record, its algorithms can be examined and its results tested by others on community benchmarks of their choice, including difficult cases that this study did not cover. Open code also allows a laboratory to regenerate a specialized branch for its own problem and to contribute the corresponding benchmark back, so that validation accumulates across users rather than residing with a single developer.

The approach does not remove the need for numerical analysis or expert judgement. AI-generated implementations can contain errors, and benchmark performance does not guarantee correct behaviour outside the tested conditions. Reference comparisons, numerical tests, version control, reproducible data sets and blind validation remain essential, and customized branches must be evaluated rather than assumed to inherit the reliability of the original software. More broadly, Sextant suggests that the relationship between scientists and computational tools can become more interactive, with researchers defining the operation they need and AI agents translating it into executable, testable software. The critical shift is not that AI replaces scientific reasoning, but that it lowers the barrier between a scientific question and the instrument needed to investigate it. In this model software becomes regenerable, experimental data provide the validation framework, and each application can improve the broader computational ecosystem.

## Methods

### Reference comparisons during development

The thaumatin data set (Pilatus detector; https://zenodo.org/records/10271) processed by Sextant Process reached 1.26 Å at CC_½_ = 0.5, against 1.27 Å with XDS and Aimless, with comparable overall statistics (62 s against 171 s on the same machine). Sextant MR solved thaumatin with the sequence-identical and the 52%-identity search models in 23 s each, against 120 s and 131 s for Phaser on the same machine.

### Benchmark sets and success criteria for MR

The 100 PDB entries had deposited structure factors, chains of 20–50 kDa and one, two or three copies in the asymmetric unit (45, 40 and 15 entries), spanning the common space groups at 1.1–2.9 Å. Each was solved with Sextant MR 0.1.11.1 from the reflection data, the deposited chain and the sequence; the program decided the space group and the number of copies itself. Space groups differing only in the handedness of screw axes were tested against each other by the final correlation of the complete solution, and one or two copies beyond the Matthews estimate were searched for whenever the solvent content allowed. A solution was scored as correct when every placed copy matched a deposited chain within 3 Å Cα RMSD after symmetry operations and allowed origin shifts. All copies were placed correctly in 44 of 45 entries with one copy, 39 of 40 with two and 14 of 15 with three; in 3RSI one of three copies was correct. The space-group test kept the correct group in all five entries where an alternative was tested, and the extra-copy search completed 2AH6 and 4MUP. Sixty-eight entries were solved within 30 s and the full set took 79 min; the slowest entries were mostly trimers or high-symmetry cells (longest 657 s, 9J2L). Wall times were recorded with the browser tab in the foreground. All calculations ran in a web browser on a single workstation GPU (WebGPU; NVIDIA GeForce RTX 4060, Lovelace architecture).

### Re-refinement benchmark

Fifty deposited structures (0.48–2.9 Å; 18 from the development set and 32 from the MR benchmark) were refined against their deposited data with Sextant Refine 0.2.35.0 for five macrocycles from the deposited coordinates, with bulk solvent, scaling, weights, the B-factor model (isotropic, mixed isotropic/anisotropic or anisotropic) and water updates chosen automatically; no parameter was tuned for any entry. The median difference in R_free_ was +0.2 points at 1.3–2.0 Å. The largest improvement was for 3GHA (R_free_ 25.4% to 18.1%) and the largest increases were 3.0–3.7 points (7TYQ and 6W4H). Bond and angle RMSDs were 0.005–0.013 Å and 0.9–1.4° apart from a few atomic-resolution entries. Refinement took a median of 3.1 min per structure and 3.8 h for the full set.

### Rebuilding agent and grid box

The grid box builds with ideal geometry from separate Ramachandran libraries for glycine and proline; because the starting window affects which solutions are found, several windows are tried along each poorly fitting segment, and candidates are ranked by real-space correlation and polished by real-space refinement. For the thaumatin test (chain B, residues 59–65, 1.29 Å), the wrong start had a density of 1.1σ in the omit map, against 2.25σ for the deposited loop.

### Grid-box optimization

Training segments (116, 3–12 residues) were omitted from eight PDB entries at 0.9–2.6 Å, and maps were calculated from the remaining model with a 0.9 Å coordinate perturbation so that each omitted segment sat at about 1σ, as an unbuilt loop does. The agent tested beam widths of 1,000, 3,000 and 8,000; angular steps of 20° and 30°; anchors moved one residue outward (which lost 16 percentage points); N→C, C→N and bidirectional building; and alternative density scores, none of which improved ranking. Each configuration was scored by whether a conformer within 1.5 Å Cα RMSD of the deposited segment was ranked first, among the top five or among the retained candidates, and by its cost. The adopted rule builds N→C with a beam of 1,000 up to four residues and from both ends, with half the beam each, from five residues on. The 121 held-out segments were not used for the choice.

### SG418

MR placed the two copies with TFZ 9.6. For each reserve segment the agent tries, in order: switching the segment on if it already sits in density; copying it from an NCS mate where it is already placed; a grid-box search of the whole loop between the two anchor residues; growing it two to three residues per round from well-fitting anchor ends; or leaving it flagged. Each correction is followed by reciprocal-space refinement and kept only if R_free_ does not rise, and placements are checked for chain continuity and clashes with symmetry mates. The final R_work_ was 21.6%, and the maximum deviation of the loop was 0.6 Å in chain A and 0.5 Å in chain B.

### Sextant Events

For MixedLigands, decoys were 200–500 Da (80% top-ranked with size-matched decoys); below a margin of 0.03 the top compound was correct in only 8–50% of events (13 and 20 events). For NSP15, Z-map events were defined by Z > 2.5 and volume ≥ 6 Å³, and fits were kept with a mean fit Z-score ≥ 2 and density coverage ≥ 0.5.

### Citrate-loss score

For each citrate copy in each data set, maps were aligned locally on a 0.5 Å grid within 7 Å of the citrate. A ground state (mean μ and spread σ of the aligned maps) was built from the data sets with the best R_free_ at equal or better resolution, and a Z-map was calculated as in PanDDA. Four signals were evaluated: (1) negative Z-scores at the citrate atoms; (2) negative mF_o_−DF_c_ density at those atoms; (3) the 2mF_o_−DF_c_ density relative to the ground-state mean, as an occupancy measure; and (4) the citrate B factor relative to that of the protein within 8 Å. Each signal was converted into a campaign-wide robust z-score using the median and the scaled median absolute deviation (1.4826 × MAD), and the four were averaged; scores ≥ 2 indicate displacement and ≥ 3 more complete loss. Poor map quality lowers the occupancy signal without necessarily producing negative difference density, and a high B factor alone does not establish depletion, so the combination separates displacement from poor data or disorder. Flagged sites were inspected in the event map, and the soaked fragment was fitted into the residual density.

### Sextant Survey

For each ligand, maps were recalculated from the deposited structure factors with that ligand omitted. Each ligand was paired with a decoy, the same molecule rotated by 180° and displaced by 2–4 Å onto neighbouring protein atoms, mimicking a ligand built into density that belongs to something else; of the decoys, 87,827 (99.7%) were classified as doubtful, 260 (0.3%) as ambiguous and 14 (0.016%) as supported. Hydrogen bonds were defined by distance only (N/O···N/O ≤ 3.4 Å).

### Ligand-placement benchmark and optimization

The 1,936 complexes had a judge score of at least 0.6, full ligand occupancy, no alternate conformations or covalent links and 8–80 heavy atoms, with each compound and PDB entry represented once. For each case the ligand was removed, maps were recalculated and the search was run without the deposited coordinates; a pose within 2 Å symmetry-aware heavy-atom RMSD was counted as correct. Initially 91.9% of cases had a correct pose among the candidates; in the initial subset, 8.4% had no candidate within 2 Å and 4.3% had a correct candidate ranked below an incorrect one. Cases were split by PDB identifier into tuning and held-out subsets. On the tuning subset the agent evaluated torsional beam widths, numbers of starting conformers, anchor configurations, torsional sampling and numbers of refined poses; the expanded search for seven or more rotatable bonds uses a wider beam, more starting conformers and additional anchors. On the held-out cases, accuracy rose from 85.7% to 93.4% for 7–10 rotatable bonds, and rigid ligands stayed at 95.9%. The policy was incorporated into Sextant Refine 0.2.29. On the full benchmark it raised recovery among all candidates from 91.9% to 96.3%, correcting 115 failures while introducing nine new ones; median search times were about 18 s up to six rotatable bonds, 58 s for 7–10 and 94 s for more than 10. The fit score was calibrated to the probability that the top-ranked pose is correct by isotonic regression on the tuning subset; 81% of held-out cases received a probability of at least 0.95, and 99% of these were correct.

## Data availability

All structures and structure-factor data used in this study are available from the Protein Data Bank (https://www.rcsb.org). The accession codes of the 100 entries of the MR benchmark and the 50 entries of the refinement benchmark, with resolution, space group, number of copies and the program used for the deposited refinement, are listed in Supplementary Table S1. The Mac1 fragment-screening data are available on Zenodo (https://doi.org/10.5281/zenodo.4716089), and the NSP15 fragment-screening data at https://doi.org/10.5281/zenodo.24303954. Benchmark inputs, outputs and logs (MR of 100 entries, re-refinement of 50 entries, grid-box benchmark, SG418 agent rounds) and the per-ligand verdicts of Sextant Survey are available on Zenodo at [ZENODO DOI].

## Code availability

Sextant is open-source software. The source code of all instruments, their software cores (shared modules, specifications and validation records) and the scripts used for the benchmarks in this paper are available at [REPOSITORY URL] under the [GNU Affero General Public License v3.0], and the version described here is archived on Zenodo at [ZENODO DOI]. Sextant also runs without installation in a web browser at www.echolifesciences.com/sextant, and Sextant Events is also distributed as a command-line program. Third-party code and data used by Sextant, with their licences and sources, are listed in the THIRD_PARTY_NOTICES file distributed with the software and shown in its About panel.

## Use of AI tools

The Sextant software was written with a large language model (Claude Opus 5.5 and Claude Fable 5.2, Anthropic) acting as a coding and benchmarking agent under the author’s direction. The model wrote and revised the source code, ran and analysed the benchmarks (including the parameter optimizations and held-out validations described here), and assisted in drafting figures and text. The author defined the scientific goals and design decisions, checked the results against deposited structures and experimental data, reviewed and edited the entire manuscript, verified the references against their sources, and takes full responsibility for the software, the interpretations and the conclusions of this paper. The rebuilding agent inside Sextant Refine is rule-based and deterministic: it uses no language model and runs locally without a network connection.

## Acknowledgements

We thank the Protein Data Bank (wwPDB, RCSB PDB, PDBe and PDBj) and the depositors of the structures and structure factors used in this work, as well as ProteinDiffraction.org for diffraction image data; without public deposition of experimental data, these benchmarks would not have been possible. We thank Schuller et al. for making the Mac1 fragment-screening data public, and the XChem team at Diamond Light Source for the NSP15 fragment-screening data. Search models were predicted with AlphaFold in ColabFold. The geometric restraint library used by Sextant Refine is derived from GeoStd (Copyright © 2009, The Regents of the University of California, through Lawrence Berkeley National Laboratory) and is redistributed under its BSD licence.

## Author contributions

A.S.G. conceived the project, directed the development and validation of the software, analysed the results and wrote the manuscript.

## References

1. Kabsch, W. XDS. Acta Crystallogr. D Biol. Crystallogr. 66, 125–132 (2010).

2. Winter, G. et al. DIALS: implementation and evaluation of a new integration package. Acta Crystallogr. D Struct. Biol. 74, 85–97 (2018).

3. Winn, M. D. et al. Overview of the CCP4 suite and current developments. Acta Crystallogr. D Biol. Crystallogr. 67, 235–242 (2011).

4. Evans, P. R. & Murshudov, G. N. How good are my data and what is the resolution? Acta Crystallogr. D Biol. Crystallogr. 69, 1204–1214 (2013).

5. McCoy, A. J. et al. Phaser crystallographic software. J. Appl. Crystallogr. 40, 658–674 (2007).

6. Murshudov, G. N. et al. REFMAC5 for the refinement of macromolecular crystal structures. Acta Crystallogr. D Biol. Crystallogr. 67, 355–367 (2011).

7. Afonine, P. V. et al. Towards automated crystallographic structure refinement with phenix.refine. Acta Crystallogr. D Biol. Crystallogr. 68, 352–367 (2012).

8. Adams, P. D. et al. PHENIX: a comprehensive Python-based system for macromolecular structure solution. Acta Crystallogr. D Biol. Crystallogr. 66, 213–221 (2010).

9. Emsley, P., Lohkamp, B., Scott, W. G. & Cowtan, K. Features and development of Coot. Acta Crystallogr. D Biol. Crystallogr. 66, 486–501 (2010).

10. Berman, H. M. & Burley, S. K. Protein Data Bank (PDB): fifty-three years young and having a transformative impact on science and society. Q. Rev. Biophys. 58, e9 (2025).

11. Binz, M., et al. How should the advancement of large language models affect the practice of science? Proc. Natl Acad. Sci. USA 122, e2401227121 (2025).

12. Aygün, E. et al. An AI system to help scientists write expert-level empirical software. Nature 654, 909–916 (2026).

13. Hungler, A., Momin, A., Diederichs, K. & Arold, S. T. ContaMiner and ContaBase: a webserver and database for early identification of unwantedly crystallized protein contaminants. J. Appl. Crystallogr. 49, 2252–2258 (2016).

14. Evans, P. & McCoy, A. An introduction to molecular replacement. Acta Crystallogr. D Biol. Crystallogr. 64, 1–10 (2008).

15. Alexa, M. Super-Fibonacci spirals: fast, low-discrepancy sampling of SO(3). In Proc. IEEE/CVF Conference on Computer Vision and Pattern Recognition, 8291–8300 (2022).

16. Matthews, B. W. Solvent content of protein crystals. J. Mol. Biol. 33, 491–497 (1968).

17. Grosse-Kunstleve, R. W., Sauter, N. K., Moriarty, N. W. & Adams, P. D. The Computational Crystallography Toolbox: crystallographic algorithms in a reusable software framework. J. Appl. Crystallogr. 35, 126–136 (2002).

18. Engh, R. A. & Huber, R. Accurate bond and angle parameters for X-ray protein structure refinement. Acta Crystallogr. A 47, 392–400 (1991).

19. Wilson, A. J. C. (ed.) International Tables for Crystallography, Vol. C: Mathematical, Physical and Chemical Tables (Kluwer Academic, 1992).

20. Wojdyr, M. GEMMI: a library for structural biology. J. Open Source Softw. 7, 4200 (2022).

21. Brünger, A. T., Kuriyan, J. & Karplus, M. Crystallographic R factor refinement by molecular dynamics. Science 235, 458–460 (1987).

22. Brünger, A. T., Adams, P. D. & Rice, L. M. New applications of simulated annealing in X-ray crystallography and solution NMR. Structure 5, 325–336 (1997).

23. Jumper, J. et al. Highly accurate protein structure prediction with AlphaFold. Nature 596, 583–589 (2021).

24. Mirdita, M. et al. ColabFold: making protein folding accessible to all. Nat. Methods 19, 679–682 (2022).

25. Pearce, N. M. et al. A multi-crystal method for extracting obscured crystallographic states from conventionally uninterpretable electron density. Nat. Commun. 8, 15123 (2017).

26. Schuller, M. et al. Fragment binding to the Nsp3 macrodomain of SARS-CoV-2 identified through crystallographic screening and computational docking. Sci. Adv. 7, eabf8711 (2021).

27. Godoy, A. S. et al. Allosteric regulation and crystallographic fragment screening of SARS-CoV-2 NSP15 endoribonuclease. Nucleic Acids Res. 51, 5255–5270 (2023).

28. Smart, O. S. et al. Validation of ligands in macromolecular structures determined by X-ray crystallography. Acta Crystallogr. D Struct. Biol. 74, 228–236 (2018).

29. Weichenberger, C. X., Pozharski, E. & Rupp, B. Visualizing ligand molecules in twilight electron density. Acta Crystallogr. F 69, 195–200 (2013).

30. Cereto-Massagué, A. et al. VHELIBS, a validating helper for ligands and binding sites. J. Cheminform. 5, 36 (2013).

31. Meyder, A. et al. Estimating electron density support for individual atoms and molecular fragments in X-ray structures. J. Chem. Inf. Model. 57, 2437–2447 (2017).

32. Pozharski, E., Weichenberger, C. X. & Rupp, B. Techniques, tools and best practices for ligand electron-density analysis and results from their application to deposited crystal structures. Acta Crystallogr. D Biol. Crystallogr. 69, 150–167 (2013).

33. Deller, M. C. & Rupp, B. Models of protein–ligand crystal structures: trust, but verify. J. Comput. Aided Mol. Des. 29, 817–836 (2015).

